# IS THE BRAZILIAN POPULATION STILL INTERESTED IN CLIMATE CHANGE?

**DOI:** 10.64898/2026.12.02.770862

**Authors:** João Victor Mendes-Silva, Yasmim Antonino Costa Santos, Ulysses Paulino Albuquerque

## Abstract

Public engagement in climate debate is increasingly important. As Latin America’s largest economy, Brazil is central to climate discourse, and public interest can shape mitigation policies. This study tests whether key climate milestones — COP meetings, IPCC reports, and news on extreme weather — raise public interest in climate change. We analyzed daily Wikipedia page views and collected news on climate extremes from major Brazilian online journals. Results show that some events produce temporary increases in attention, but overall public engagement has declined over time, especially after the COVID-19 pandemic.

## 1 Introduction

The intensification of climate change has led to a higher frequency of extreme events, adversely affecting the global climate, ecosystems, and economic systems (Intergovernmental Panel on Climate Change, 2021). Media outlets have increasingly emphasized the diverse consequences of these events (Hopke 2020; Shehata et al. 2022). In recent years, public engagement in climate discussions has been recognized as essential for both the development and implementation of effective policies and for understanding the challenges faced by different societies (Sachs et al. 2019; Norström et al. 2020; Murunga et al. 2024). However, most policies remain insufficient in mitigating the ongoing impacts of climate change (Akpuokwe et al. 2024).

In this context, researchers participating in the Conference of the Parties (COP), a multinational event focused on discussing climate change mitigation policies (COP 2023), along with reports issued by the Intergovernmental Panel on Climate Change (IPCC), have sought to include the public in the climate debate (IPCC 2019; Aczel and Makuch 2023). Brazil, the largest economy in Latin America, plays a central role in this global discussion (Octaviano et al. 2016). However, there is a gap in knowledge regarding the level of interest and engagement of the Brazilian public on this topic (Takahashi et al. 2023).

The COP is a central event in climate change discussions, as its meetings resulted in both the Kyoto Protocol (UNFCCC 1997) and the Paris Agreement (Horowitz 2016), two significant milestones in the fight against climate change (Mor et al. 2024). Additionally, the United Nations Environment Programme (UNEP) and the World Meteorological Organization (WMO) established the IPCC to provide world leaders with scientific assessments on the current state of climate change, its future implications, and the actions needed to mitigate its impacts (Scott et al. 2024). These events are crucial in combating the climate crisis, emphasizing communication and public engagement (Moser 2014; Pidcock et al. 2021).

Media coverage of environmental issues, such as pollution and natural disasters, is essential for informing and raising awareness among the population (Thaker 2024). Research indicates that extreme weather events increase online interest in the topic, with a significant rise in searches and discussions following these events (Tan and Maharjan 2018; Shen et al. 2023). Direct experience with such phenomena heightens individual awareness of climate change (Konisky et al. 2016).

In recent years, social media has become one of the primary sources of information for billions of people worldwide, with more than five billion active users globally. Brazil, in particular, leads in social media usage, averaging three hours and 49 minutes daily (Dixon 2024a; 2024b). Social media has become a space where people express their opinions on various issues, including climate change, and numerous studies have used these platforms to understand public opinion on the subject (Roxburgh et al. 2019; Falkenberg et al. 2022; Golder and Graham 2024).

Beyond social media, other online platforms can be used to measure public interest in specific topics, with Wikipedia being one such platform. Given its extensive database and potential for temporal analysis, Wikipedia is a promising tool for assessing public interest in climate change (Guedes-Santos et al. 2021; Arroyo Machado et al. 2024). As a free and accessible encyclopedia, it is widely used by the general public. The access to Wikipedia pages represents an information-seeking behavior which mostly demonstrates a high interest in a specific topic. However, little is known about the quality of the information available on climate change on this platform. Evaluating this quality is crucial to ensuring the public has access to reliable, scientifically grounded information on this important topic.

In light of these considerations, our objective is to analyze public interest in climate change among the Brazilian population based on data available on Wikipedia. We hypothesize that factors such as (1) media coverage of climate extremes, (2) the release of IPCC reports, and (3) COP events increase this interest. We expect to observe a rise in the number of visits to climate change-related pages for these three events compared to days without these events.

After measuring public interest, we will assess the quality of Wikipedia’s climate change content, considering that the platform aims to provide easily accessible information to the general public. Assessing the accuracy and relevance of this information is essential to understanding whether Wikipedia is fulfilling its informative role, particularly in relation to a subject as crucial and complex as climate change.

## 2 Methodology

### 2.1 Retrieving data from Wikipedia

The data used to achieve the objectives of this study were obtained through an emerging methodology called culturomics of human behavior, which seeks to understand aspects of human behavior using large digital databases (Albuquerque et al. 2023). To access the data available on Wikipedia, we utilized the platform’s Application Programming Interface (API), which is freely available. Through this API, we collected information on the number of accesses to pages within the “Climate Change” category and its associated subcategories, excluding those that do not address anthropogenic climate change.

The number of daily accesses was recorded individually for each page. Then, we summed the total accesses of all observed pages in the category for each day, obtaining an aggregated and homogeneous value. Since Wikipedia pages are separated by language, we exclusively analyzed accesses to the pages of the Portuguese version, also known as the Lusophone Wikipedia. Although users from various countries access the platform, approximately 80% of the users of the Portuguese version are Brazilian (Wikipedia 2026a). For the analysis of Wikipedia articles related to “Climate Change,” we conducted a first data collection covering the period from October 1, 2015, to May 12, 2024. Wikipedia views were obtained using the ‘pageviews’ package v0.6.0 (Keyes and Lewis 2024), written for the R software.

To analysis the overall trend of visualization in Wikipedia, we subsequently conducted a second, independent data collection in 2026, using a broader dataset encompassing all pages of the Lusophone Wikipedia rather than only the climate change-related articles. For this dataset, we obtained monthly page-view counts from January 2016, the earliest date available through Wikidata, to July 2026. We did not collect the views from August, since the month hadn’t finished yet and could compromise our data.

Each Wikipedia page is assigned a rating that reflects the quality of its writing and cited sources. These ratings range from Quality 1 (or Stub-class/Start-class in English Wikipedia), which represents pages that are still in the draft stage, with low reliability and few or no citations, to the highest ratings, such as Quality 4, 5, and (or A, GA – Good Article and FA – Featured Article classes), which indicate pages that community editors have reviewed and meet minimum requirements for quality, formatting, and use of reliable sources, making them suitable for scientific use (Wikipedia 2026a). Pages with these higher ratings have editing restrictions.

Based on these ratings, we used the WikiRank Project. The project provides an automated quality assessment of Wikipedia articles across different language editions using Wikidata data (Wikipedia 2026b). The score ranges from 0 to 100 and is based on quantitative indicators, including the number of references, section headings, article length, images, and unique editors, compared with articles classified as Featured Articles (FA).

With this, we assessed the quality and reliability of pages extracted from the “Climate Change” category to determine the adequacy of the information presented to the public.

### 2.2 COP and IPCC data

Data on COP dates were obtained from the United Nations Climate Change (COP, 2023) website, while IPCC report release dates were extracted from The Intergovernmental Panel on Climate Change (IPCC, 2023) website. For both, we considered the seven days following the release of each report, as this is the average period of attention given by the news media to these events (O’Neill et al. 2015). Only events that occurred after October 2015 were included in the analysis.

### 2.3 News Web scraping

Due to the difficulty in accessing centralized records of extreme weather events in Brazil, we used news publications in Portuguese as a proxy source to identify such phenomena between 2015 and 2024. We selected the most visited news websites in the country, according to data from the digital traffic analysis platforms Similarweb and ComScore, which indicate the most visited websites. Based on these analyses, we defined the five leading portals: Globo (globo.com), UOL (noticias.uol.com.br), Terra (terra.com.br), Metrópoles (metropoles.com), and Yahoo (yahoo.com). However, Yahoo was excluded from the analysis because its reports about climate change were not written in Portuguese. Other websites were discarded because they represented less than 2% of the accesses of the Brazilian public.

The selected websites underwent data scraping on Google News, where we extracted the information generated by the platform for later analysis. The keywords used to define the climate extremes of each year were taken from chapter 11 of the sixth IPCC report (IPCC, 2023). The main words used were: “heat wave,” “flood,” “cyclone,” “storm,” “rain,” and “drought,” as well as more general terms such as “climate extreme” and “climate change.” We created a search key with these keywords, including the website URL from which the data would be extracted, the specific climate event, and the year of interest (e.g., site.com flood “2017”). Data scraping from the news websites was performed with the ‘rvest’ v1.0.4 package (Wickham 2024), written for the R software.

For each combination, we obtained the 100 most relevant news items from each website between October 1, 2015 and May 12, 2024. However, due to the large amount of news about phenomena attributed to climate extremes in Brazil and abroad, we adopted specific criteria to select the most prominent event of each year. Among the multiple reports available, we chose the news item published on all four selected websites, with a maximum difference of one day between publications. Additionally, we prioritized events with a longer impact duration on consecutive days.

These criteria were established to approximate the most notable climate extremes in the country, that is, those that probably had greater visibility and, therefore, a more significant impact on the population’s perception of climate events. This allowed us to infer better which events were widely recognized and discussed, helping to correlate public interest with the frequency and intensity of reported extreme weather events.

### 2.4 Model and Analysis

#### 2.4.1 Lusophone Wikipedia’s total page views

To assess temporal variation in the Lusophone Wikipedia’s total page views, we employed an Autoregressive Integrated Moving Average (ARIMA) model, a widely used framework for analyzing and forecasting time-series data while accounting for temporal dependence, best suited for short time forecasting. This approach was selected because Wikipedia page views constitute a sequential time series in which observations are not statistically independent, as patterns in public attention may persist across consecutive time points and may exhibit temporal dependence and seasonality. The model was fitted using the ‘auto.arima’ function in R, through the ‘forecast’ v9.0.2 (Hyndman et al. 2026) package, with seasonal effects considered and an exhaustive automated model selection procedure. A sequential time variable was included to estimate the overall temporal trend in page views. The coefficient of this variable represented the direction and magnitude of the trend. Its standard error was obtained from the model’s variance-covariance matrix, and a 95% confidence interval was calculated. Trends were considered significant when the confidence interval did not include zero, with positive values indicating an increasing trend and negative values indicating a decreasing trend.

#### 2.4.2 Wikipedia’s Climate Change

Since Wikipedia’s page views data did not follow a normal distribution, considering the Shapiro-Wilk test (p-value = 2e-16), for assessing if the quality of Wikipedia’s pages had any effect on the number of views it received (i.e. the public interest), we did a Spearman’s rank correlation coefficient test. Spearman’s correlation coefficient (ρ) was used because it is a non-parametric measure of association that does not require the variables to follow a normal distribution. The strength and direction of the association were assessed based on the estimated correlation coefficient.

Then, we used a Generalized Linear Mixed Model (GLMM) to test the influence of COPs, IPCC reports, and news about extreme weather events on daily page views of Wikipedia pages. The sum of daily page views of each page was considered as the response variable, while the different events were used as predictor variables. To account for temporal dependence and unobserved variation among dates, including recurring seasonal patterns in page views, date was included as a random effect.

After collecting the data, we observed that starting in 2020, Wikipedia views followed a sharp and constant decline. Given this observation, we performed the Mann-Kendall test to observe the temporal trend of the data. We chose to separate our analyses into two time ranges, from 2015 to 2019 and from 2020 to 2024, due to the considerable variation in the data that occurred from 2020 onwards, which compromised the accuracy of the model.

To select the days included in the models, we followed a monthly criterion, which considered: (1) the days of the month with the occurrence of a climate event, COP, or release of an IPCC report; and (2) the days in the previous month, used for comparison. Days with overlapping events were excluded from each model, aiming to guarantee the independence of the predictor variables and avoid biases in the analyses. The models’ marginal and conditional R^2^ values were calculated using the R software’s ‘MuMIn’ package (Kamil 2024).

For assessing if the quality of Wikipedia’s pages had any effect on the number of views it received (i.e. the public interest), we did a Spearman’s rank correlation coefficient test. Spearman’s correlation coefficient (ρ) was used because it is a non-parametric measure of association that does not require the variables to follow a normal distribution. The strength and direction of the association were assessed based on the estimated correlation coefficient.

All testing and analysis were performed using R programming software v4.3.3. Data collection was first done on May 12, 2024. After the 2025 Conference of the Parties in Belém, Brazil, we redid our COP analysis to observe for any new effects.

## 3 Results

### 3.1 Wikipedia pages

The temporal dynamics of the Lusophone Wikipedia’s page views (Figure 1) were analyzed using a seasonal ARIMA model. The model selection procedure identified a seasonal ARIMA model with two non-seasonal and two seasonal autoregressive terms. The inclusion of time as an external regressor allowed us to explicitly assess the direction and magnitude of the temporal trend. Although the estimated trend was positive, its 95% confidence interval included zero, indicating that there was no statistically significant linear temporal trend in Wikipedia page views during the study period.

**Figure 1.**
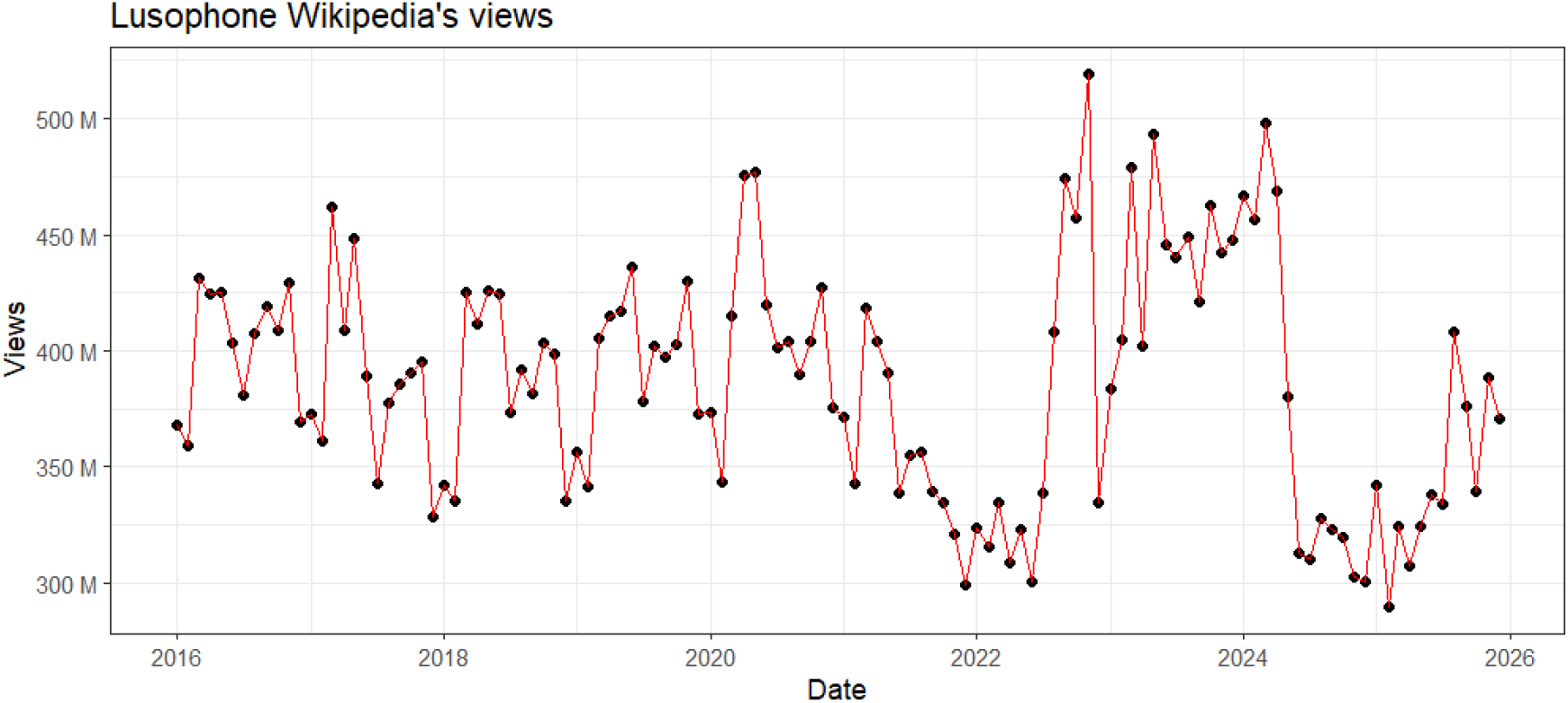
Temporal trend of views within all pages of the Lusophone Wikipedia. Each point refers to one month, and its value is equivalent to the total monthly views all pages have received. The data was retrieved through Wikidata.

Model performance indicated a relatively low prediction error, with a mean absolute percentage error of approximately 7% in the training data. The Ljung-Box test showed no significance (p value = 0.394), indicating the model was able to capture all the dataset autocorrelation. The residual error measures and information criteria are presented in Table 1, together with the estimated autoregressive parameters and the temporal trend coefficient.

**Table 1.**
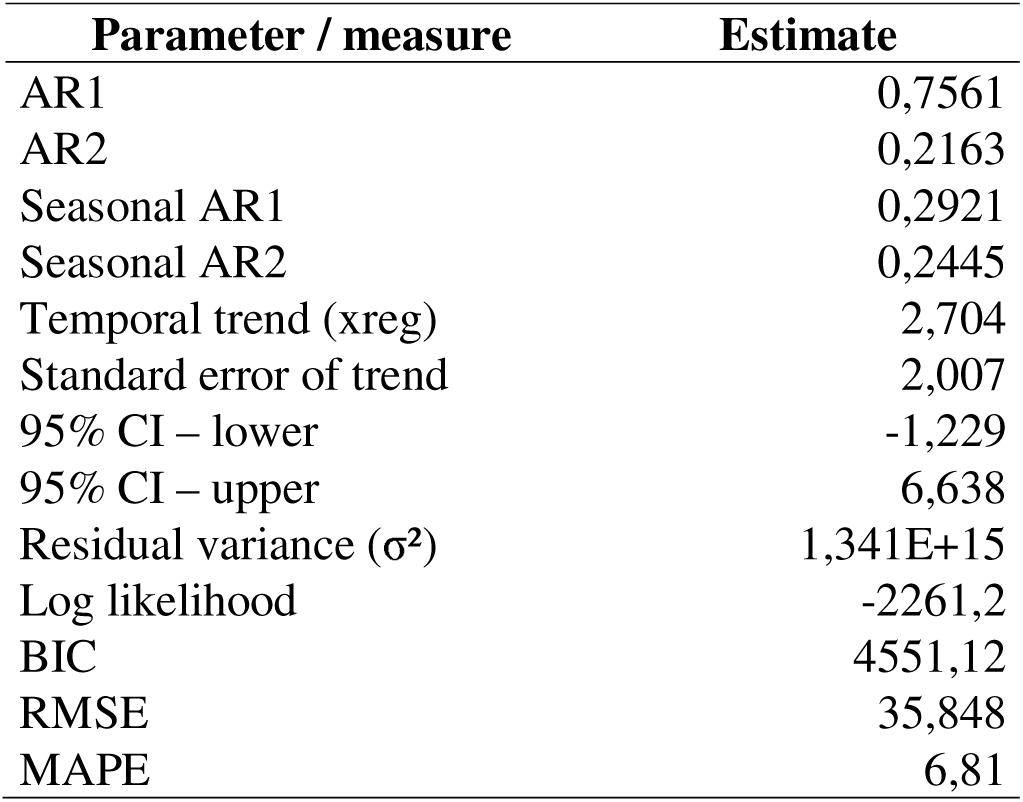
Parameters and performance measures of the regression with seasonal ARIMA errors fitted to Lusophone Wikipedia’s page views. The best-fitting model without an explicit trend component was a seasonal ARIMA(2,0,0)(2,0,0)[12] model with zero mean. The model included two non-seasonal autoregressive terms (AR1; AR2) and two seasonal autoregressive terms (SAR1; SAR2), indicating temporal dependence at both non-seasonal and annual seasonal scales. The model had a MAPE of 6.79%, which indicates a relatively low average percentage error in the training set.

| **Parameter / measure** | **Estimate** |
|---|---|
| AR1 | 0,7561 |
| AR2 | 0,2163 |
| Seasonal AR1 | 0,2921 |
| Seasonal AR2 | 0,2445 |
| Temporal trend (xreg) | 2,704 |
| Standard error of trend | 2,007 |
| 95% CI – lower | -1,229 |
| 95% CI – upper | 6,638 |
| Residual variance (σ<sup>2</sup>) | 1,341E+15 |
| Log likelihood | -2261,2 |
| BIC | 4551,12 |
| RMSE | 35,848 |
| MAPE | 6,81 |

Page views of Wikipedia’s “Climate Change” category and associated subcategories varied considerably. The Mann-Kendall test indicated a negative trend in interest in these pages (Figure 2). At the time of data collection, the main category contained 73 pages, along with 124 additional pages from three associated subcategories: “Climate Change,” “Global Warming in Brazil,” and “Global Warming,” totaling 197 pages. Of these, only 142 met the selection criteria and were not duplicated across subcategories, resulting in the final dataset. Analyzing the quality of these pages revealed that only a few had a rating of 90 or higher, with most pages ranging from 49 to 10, indicating a prevalence of information with low reliability (Table 2).

**Fig. 2.**
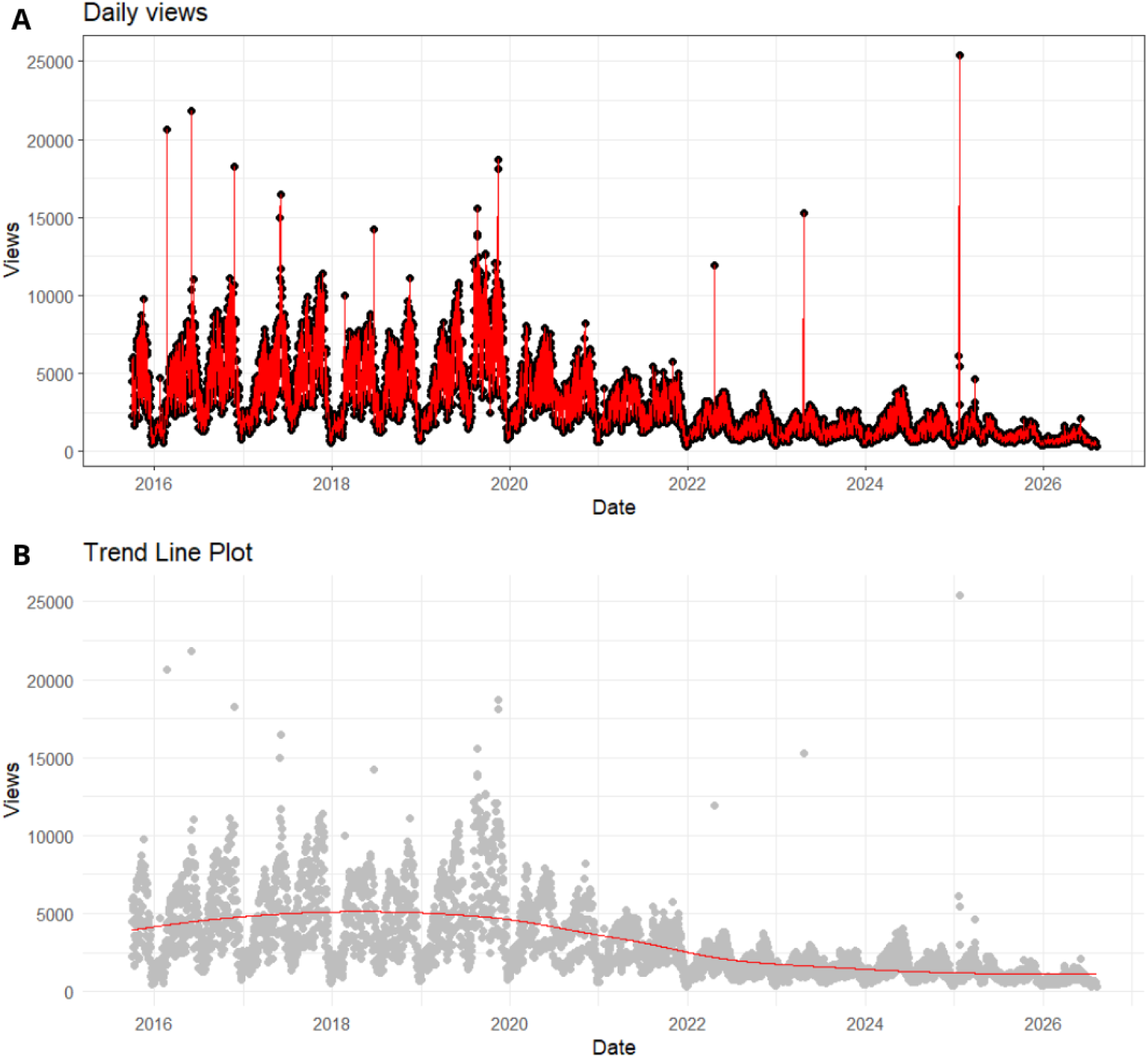
(A) Temporal trend of views within Wikipedia. Each point refers to one day, and its value is equivalent to the total daily views the pages received that day. The pages extracted were only those present in the categories “Climate Change,” “Climate Change and Society,” “Global Warming in Brazil,” and “Global Warming.” The highest peak of views happened on January 21^st^, 2025, and the most accessed page was *Acordo de Paris (2015)* (Paris Agreement). (B) Temporal trend of views of these pages over time. A constant decrease can be observed since 2020 (tau = -0.484, 2-sided P-value = < 2.22e-16)

**Table 2.** Number of Wikipedia pages by quality rating. We included some examples of Wikipedia articles with the corresponding rating.

| Rating | Number of Wikis | Example of Lusophone Wikipedia articles with corresponding rating |
|---|---|---|
| 100 - 90 | 16 | *Aquecimento Global* (Global Warming); *Deflorestação* (Deforestation); *Aquecimento oceânico* (Ocean heat content) |
| 89 - 70 | 12 | *Acordo de Paris (2015)* (Paris Agreement); *Mulheres e mudanças climáticas* (Women in climate change); *Negacionismo climático no Brasil* (Climate denial in Brazil) |
| 69 - 50 | 17 | *Antropoceno* (Anthropocene); *Acidificação oceânica* (Ocean acidification); *Ecoansiedade* (Eco-anxiety) |
| 49 - 30 | 34 | Naomi Oreskes; *Banco Mundial de Sementes de Esvalbarde* (Svalbard Global Seed Vault); Joan Feynman |
| 29 - 10 | 54 | Carlos Rittl; James Hansen; Cowspiracy |
| 9 - 0 | 8 | *Na Cidade sem Meu Carro* (European Mobility Week); *Efeito Callendar* (Callendar Effect); *Modelo climático* (Climate Model) |

Our Spearman’s rank correlation revealed that article quality was positively and moderately correlated with page views (r_s_ = 0.566, P-value < 0.001), indicating that articles with higher quality scores are the ones which attract greater public attention.

### 3.2 Model results

With the web scraping from Google News from October 1, 2015 to May 12, 2024, using various search keys, we obtained 12,323 news reports. After removing duplicates, 10,826 unique reports remained, averaging approximately 1,203 annually. Applying our selection criteria, we identified 10 news articles representing 81 days of coverage of extreme weather events. Additionally, we included the dates of the COP meetings and the weeks following the release of IPCC reports, totaling 106 and 57 days, respectively. We identified 244 days associated with relevant events and 2,902 days without any recorded events.

Our analysis showed that news coverage significantly positively affected Wikipedia page views only during the 2015–2019 period. A similar effect was observed for IPCC report releases in the 2020–2024 period. However, no significant effect was found for COP meetings (Table 3, Figure 3), even when including the meeting that happened in Brazil (P-value = 0.0681).

**Figure 3.**
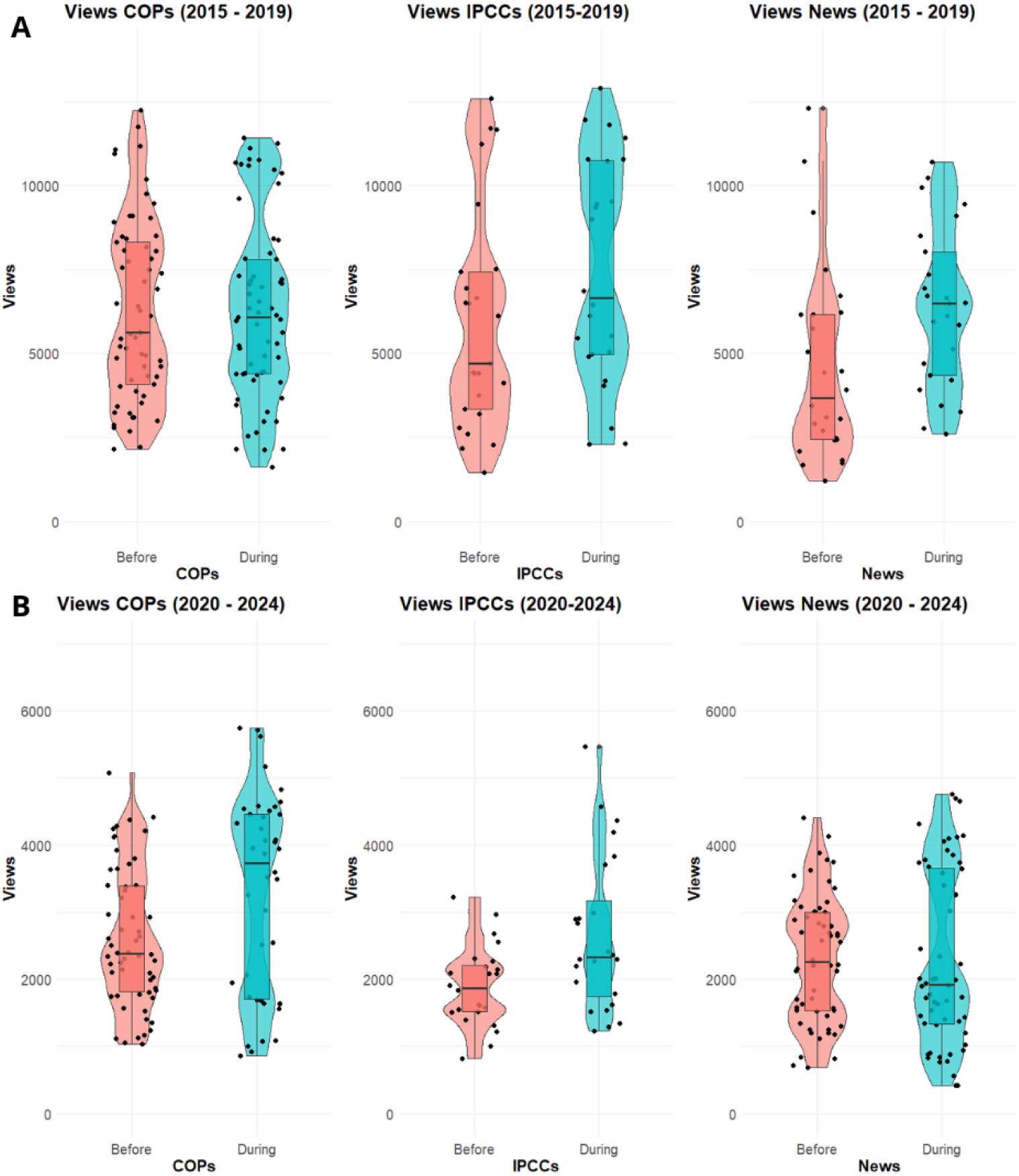
Distribution of daily views on Wikipedia before and during the three distinct time frames (COPs, IPCC reports, and News), from 2015-2019 (A) and 2020-2024 (B). The graphs have different scales, and it can be seen that, in the second time frame, the peak views of each event have much lower values.

**Table 3.** Table summarizing the Generalized Linear Mixed Models for COP, IPCC, and News, explaining the effect and significance of the number of daily views on the occurrence of each time frame (P-value = 0.05). Only the news and IPCC reports significantly influenced the increase in views. R ^2^ _m_ and R ^2^ _c_ refer to the marginal model (considering only fixed effects) and the conditional model (considering both fixed and random effects). *: significant values.

| Events 2015 - 2019 |  |  |  |  |  |  |
| Event | Estimate | Std. Error | Z-value | P-value | R<sup>2</sup><sub>m</sub> | R<sup>2</sup><sub>c</sub> |
|---|---|---|---|---|---|---|
| COP | -0.04 | 0.09 | -0.47 | 0.639 | 0.002 | 0.002 |
| IPCC | 0.26 | 0.16 | 1.70 | 0.088 | 0.057 | 0.057 |
| News | 0.43 | 0.14 | 2.97 | 0.003* | 0.150 | 0.150 |
| Events 2020 - 2024 |  |  |  |  |  |  |
| Event | Estimate | Std. Error | Z-value | P-value | R<sup>2</sup><sub>m</sub> | R<sup>2</sup><sub>c</sub> |
| COP | 0.18 | 0.10 | 1.88 | 0.06 | 0.034 | 0.034 |
| IPCC | 0.30 | 0.11 | 2.81 | 0.005* | 0.144 | 0.144 |
| News | -0.09 | 0.11 | -0.84 | 0.4 | 0.006 | 0.006 |

## 4 Discussion

Our results indicate that only news about climate extremes and IPCC reports influenced public interest in climate change in Brazil, but each had an impact during different periods. We also observed a sharp and sustained decline in Wikipedia’s “Climate Change” page views from 2020 onward, following a continuous downward trend. However, the same pattern was not observed in the overall views of the Lusophone Wikipedia, suggesting that public interest in Brazil is declining specifically in relation to climate change.

This phenomenon can be explained by the Finite Attention Well hypothesis, which suggests that focusing on other concerns diminishes when attention is directed toward a particular threat (Sisco et al. 2023). This effect was particularly evident during the COVID-19 pandemic, when media coverage overwhelmingly focused on case numbers and public health responses, reducing attention to climate change (Stoddart et al. 2023). News media has historically been a primary source of public awareness about climate change (Pearce et al. 2019; Newman et al. 2021). From 2015 to 2019, discussions on climate change, its consequences, and potential mitigation strategies were at their peak. However, in 2020, media attention shifted toward the pandemic, leading to a decline in public engagement with climate change issues (Lyytimäki et al. 2020; Spisak et al. 2022).

However, a decline in interest does not necessarily equate to a decline in concern. Sisco et al. (2023) found that, despite media attention being dominated by COVID-19, people in China, the USA, and Italy continued to express high levels of concern about climate change, sometimes linking both crises under a shared sense of urgency. The increasing cases of eco-anxiety, especially in Brazil (Barros et al. 2024; Thereza Couto et al. 2025), also show that, despite the lack of informational behavior, there’s still a concern about the changing environment and climate.

This persistent concern is reflected in our results regarding the impact of IPCC reports. These reports reach diverse audiences through multiple media channels, including social media summaries (Newman 2017) and news articles that incorporate their findings into political and social discussions on the climate crisis (Painter et al. 2024).

Furthermore, Ogunbode et al. (2020) found that exposure to the IPCC report on the 1.5 °C warming threshold was associated with increased public concern about climate change, highlighting the reports’ influence on public perception. In 2022, two major IPCC reports were released quickly, followed by a synthesis report in March 2023. The close timing of these publications, combined with repeated media coverage, likely amplified public exposure to the IPCC’s findings. According to Cultural Evolution Theory, the frequency of exposure to information increases the likelihood that people will adopt it (Mesoudi 2011). In this case, it means that heightened exposure to the IPCC’s work through multiple media platforms likely contributed to an increased climate-related interest.

Regarding the quality of Wikipedia pages, while the platform provides extensive content on topics such as politics, natural sciences, and history, it is predominantly used for entertainment-related searches, such as movies and celebrities (Lehmann et al. 2014; Okoli et al. 2014). Importantly, readers’ preferences do not necessarily correspond to editorial activity: highly viewed articles are not always those receiving the greatest amount of editing, indicating that public attention and editorial attention represent partially distinct dimensions of Wikipedia use (Lehmann et al., 2014). As a result, most pages related to climate change receive relatively little attention and are of lower quality.

In our study, however, we found a positive association between public interest, measured through page views, and article quality among climate change-related pages. This pattern may be partly explained by differences in the breadth and topical centrality of the articles. More general topics, such as *Global Warming* and *Deforestation*, encompass broader conceptual domains and are likely to be relevant to a wider audience than more specific climate-related topics. Consequently, these articles attract attention from both readers and editors with diverse interests and expertise, potentially increasing opportunities for their content to be updated and refined. Previous research supports the idea that the position of an article within Wikipedia’s knowledge hierarchy can influence the amount of editorial attention it receives, although greater editorial attention does not necessarily translate into higher quality (Lerner & Lomi, 2018). Thus, our finding suggests that, within the specific domain of climate change, the most publicly accessed articles may also tend to be those that have accumulated greater editorial development and consequently achieved higher quality scores.

## 5 Conclusion

Our findings reveal a declining interest in climate change, with only a few events capable of positively influencing public engagement. Given the ongoing climate crisis and the goals set by the COP and IPCC to foster public participation in climate discussions, this trend is concerning and unsustainable. Since our analysis focuses on the Brazilian public, one of the key global actors in addressing climate change, similar patterns likely exist in countries with less engagement in climate debates. We also observed that the COVID-19 pandemic was pivotal in decreasing interest in climate change. However, we recommend that future studies explore additional factors contributing to this phenomenon and its broader consequences.

## Acknowledgments

We thank Dr. Aníbal Silva Cantalice for his help with data analysis.

## Author Contributions

UPA conceived the research idea. JVMS conducted the data collection and analysis, interpreted the results, and wrote the initial draft. YACS guided the discussion and critically revised the manuscript. UPA interpreted the results, guided the discussion, and critically revised the manuscript. All authors approved the final version of this manuscript.

## Ethics approval

Not applicable.

## Consent to participate

Not applicable.

## Consent for publication

Not applicable.

## Data Availability

The scripts and datasets generated during and/or analyzed during the current study are available at https://github.com/jvms-bio/climatechange_interest

